# HEIRLOOM: GPU accelerated reconstruction of single cell lineage trees from mitochondrial heteroplasmy

**DOI:** 10.64898/2026.12.01.769846

**Authors:** Ivan Merelli

## Abstract

**Summary:** MitoDrift reconstructs single cell lineage trees from somatic mitochondrial DNA mutations with a Wright-Fisher hidden Markov tree. Its tree search and phylogenetic MCMC run on CPU and need tens of gigabytes of memory for a few thousand cells. HEIRLOOM is a GPU implementation of the same model. In compatibility mode it reproduces every step of MitoDrift. On a public dataset with lentiviral barcodes (1,362 cells) and on 12 simulated datasets of 1,000 to 16,000 cells, the starting tree, the fitted parameters (relative difference below 0.000005) and the final maximum likelihood tree are identical to those of MitoDrift. A full run is 2.2 to 5.5 times faster on one GPU than MitoDrift on 10 CPU cores (51 min instead of 4.7 h on 16,000 cells), and uses 0.8 to 8.6 GB of host memory instead of 11 to 137 GB. The speed can be spent on longer analyses. An MCMC ten times longer than the default of MitoDrift gives purer clades on the lentiviral barcodes than MitoDrift and than the published tree, and a deeper search by subtree pruning and regrafting with parallel tempering recovers true clades with higher precision on simulated data. On 7,677 bone marrow progenitors from a public dataset, HEIRLOOM returned the tree of MitoDrift in 10 min instead of 1 h and showed that the default MCMC of MitoDrift overstates clade support at this scale, and that MitoDrift trees depend on the number of threads used for neighbour joining.

**Availability and implementation:** HEIRLOOM is written in Python and CUDA. Source code and documentation are available at https://bioinfolita.itb.cnr.it/gitlab/custom/heirloom under the GPL-3.0 licence. The output includes a MitoDrift R object, so downstream MitoDrift functions run unchanged.

**Supplementary information:** Supplementary data are available at *Bioinformatics* online.

## 1 Introduction

Somatic mitochondrial DNA mutations are natural lineage barcodes that can be read together with chromatin or transcriptome in the same cell [3]. MitoDrift [1] infers a cell phylogeny from these sparse heteroplasmy counts with a Wright-Fisher hidden Markov tree. Allele frequencies drift along branches, cells are observed through a binomial emission with a sequencing error term, and the likelihood is computed by belief propagation over the tree [5]. The pipeline builds a rooted neighbour joining (NJ) tree [6, 7], estimates mutation, error and drift parameters on it by expectation maximisation, refines the topology by greedy nearest neighbour interchange (NNI), and samples clade supports by phylogenetic MCMC. The tree trimmed by clade support is used downstream.

Each greedy NNI iteration rescores all 2*n* neighbours of a tree with *n* cells, and each MCMC step updates partial likelihoods along the path from the moved node to the root. On a few thousand cells a full run takes hours and tens of gigabytes of memory. HEIRLOOM moves these computations to one GPU, reproduces the numerical choices of MitoDrift so that results can be compared one to one, and makes every departure from MitoDrift an explicit option.

## 2 Implementation

HEIRLOOM is a Python command line pipeline (`numba` for data handling, NJ and parameter fitting) driving CUDA kernels that implement the MitoDrift likelihood. It uses the same discretised Wright-Fisher transition matrix (*k* = 20 frequency bins, population size 600), the same binomial emission and the same root prior. The stages are (1) loading of the cell by variant count table in MitoDrift format, (2) rooted NJ tree, (3) parameter estimation, (4) maximum likelihood topology search, (5) MCMC on several chains with clade supports and the average standard deviation of split frequencies, and (6) export of an annotated Newick tree and of a MitoDrift R object.

### Kernels

An MCMC move changes the partial likelihoods of every ancestor of the moved node. A single kernel walks this path on the GPU, one thread block per group of variants (variants are independent), instead of one launch per ancestor. The message from a child to its parent is computed as 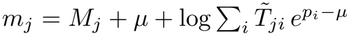, with 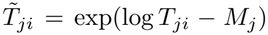 precomputed, *M*_*j*_ = max_*i*_ log *T*_*ji*_ and *µ* = max_*i*_ *p*_*i*_. This needs one exponential per bin instead of one per pair of bins, and falls back to the direct log sum of exponentials if a scaled sum underflows. Log likelihoods agree with the direct form within 10^*−*11^.

### Compatibility mode

Floating point order matters for NJ. Many cell pairs have tied or nearly tied distances, so the last bit of a sum can change which pair is joined first. HEIRLOOM therefore reimplements `ape::nj` exactly (selection by strict minimum, node ordering and summation order) in a multithreaded form whose join sequence equals the serial one. It computes the Manhattan distance on variant allele frequencies with the summation order of the routine called by MitoDrift, which is `stats::dist` when MitoDrift runs NJ on one core and `parallelDist::parDist` (two interleaved accumulators) when it runs on several (option `r_ncores_nj`). Parameters are fitted with a reimplementation of the MitoDrift expectation maximisation. Belief propagation gives expected transition counts and leaf posteriors, L-BFGS-B optimises (*n*_gen_, log *ε*) with transition matrices interpolated between integer generations, and Brent minimisation fits the error rate. Variant filtering, the number of NNI iterations and the MCMC settings follow the MitoDrift options of the same name.

### Longer analyses

Three options go beyond the defaults of MitoDrift. The first runs a longer MCMC (option `mcmc_iter`). The second runs more greedy NNI iterations (option `ml_iter`). The third searches by subtree pruning and regrafting (SPR), fits the parameters again between search rounds and uses parallel tempering in the MCMC.

## 3 Results

We used the pLARRY lentiviral barcoding dataset released with MitoDrift [1, 2] (1,362 cells and 697 variants, with one lentiviral barcode per cell as an independent clone label) and data simulated from the Wright-Fisher model on trees of clonal expansion (Supplementary Section S1). Series A has 400 variants and 1,000 to 16,000 cells. Series B has as many variants as half the number of cells, with 1,000 to 4,000 cells, and is used for accuracy against the true tree. As a large real dataset we used the progenitor library of donor Young2 of the ReDeeM study [3, 4] (Supplementary Section S5). MitoDrift (`run_mitodrift_em.R`, 10 cores) and HEIRLOOM (one NVIDIA RTX PRO 6000, 10 CPU threads) ran on the same host with the settings of MitoDrift, which are 10 NNI iterations and 8 MCMC chains of 35,000 iterations with burn in 3,500.

### Reproduction

On all 13 datasets of pLARRY and series A, HEIRLOOM in compatibility mode keeps the same cells and variants as MitoDrift, builds the same NJ tree (0 differing bipartitions), estimates the same parameters (largest relative difference 0.000004) and returns the same maximum likelihood tree (Table 1). The same holds on series B. Clade supports are MCMC estimates and differ between runs of either tool. On pLARRY their mean absolute difference between HEIRLOOM and MitoDrift (0.057 and 0.061 for two HEIRLOOM seeds) equals the difference between two HEIRLOOM runs with different seeds (0.064). Across series A it grows with the number of cells, from 0.04 to 0.15 (Table 1).

**Table 1:** HEIRLOOM reproduces MitoDrift. RF, bipartitions differing from the NJ tree (`tree_init`) and from the final tree (`tree_ml`) of MitoDrift, out of all nontrivial bipartitions. Max rel. diff., largest relative difference of *n*_gen_, *ε* and error rate. Support MAD, mean absolute difference of clade supports. Time and memory, wall clock time and peak host memory.

|  |  |  |  |  |  |  | Time |  | Memory (GB) |  |
| Dataset | Cells | Variants | RF NJ | RF final | Max rel. diff. | Support MAD | MitoDrift | HEIRLOOM | MitoDrift | HEIRLOOM |
|---|---|---|---|---|---|---|---|---|---|---|
| pLARRY | 1,362 | 697 | 0 | 0 of 2,718 | 0.000001 | 0.06 | 9:45 | 3:07 | 17 | 1.1 |
| 1000 s1 | 1,000 | 382 | 0 | 0 of 1,994 | 0.000001 | 0.04 | 4:35 | 2:00 | 12 | 0.8 |
| 1000 s2 | 1,000 | 375 | 0 | 0 of 1,994 | 0.000001 | 0.04 | 5:01 | 2:15 | 11 | 0.8 |
| 1000 s3 | 1,000 | 375 | 0 | 0 of 1,994 | 0.000001 | 0.05 | 5:26 | 2:14 | 12 | 0.8 |
| 2000 s1 | 2,000 | 391 | 0 | 0 of 3,994 | 0.000003 | 0.05 | 9:24 | 3:17 | 22 | 1.3 |
| 2000 s2 | 2,000 | 379 | 0 | 0 of 3,994 | 0.000001 | 0.06 | 9:47 | 3:43 | 22 | 1.3 |
| 2000 s3 | 2,000 | 388 | 0 | 0 of 3,994 | 0.000001 | 0.06 | 10:57 | 3:54 | 22 | 1.3 |
| 4000 s1 | 4,000 | 389 | 0 | 0 of 7,994 | 0.000003 | 0.08 | 21:09 | 6:28 | 43 | 2.4 |
| 4000 s2 | 4,000 | 395 | 0 | 0 of 7,994 | 0.000003 | 0.08 | 29:01 | 8:03 | 46 | 2.4 |
| 4000 s3 | 4,000 | 394 | 0 | 0 of 7,994 | 0.000003 | 0.08 | 51:04 | 13:50 | 46 | 2.4 |
| 8000 s1 | 8,000 | 399 | 0 | 0 of 15,994 | 0.000002 | 0.12 | 1:00:38 | 12:32 | 84 | 4.5 |
| 8000 s2 | 8,000 | 400 | 0 | 0 of 15,994 | 0.000004 | 0.12 | 2:15:18 | 27:32 | 87 | 4.5 |
| 16000 s1 | 16,000 | 400 | 0 | 0 of 31,994 | 0.000002 | 0.15 | 4:43:34 | 51:22 | 137 | 8.6 |

### Speed and memory

HEIRLOOM was 2.2 to 5.5 times faster than MitoDrift, and the gap grows with the number of cells (Fig. 1a). It was 3.1 times faster on pLARRY (3.1 against 9.8 min) and 5.5 times faster on 16,000 cells (51 min against 4.7 h). Peak host memory was 0.8 to 8.6 GB for HEIRLOOM and 11 to 137 GB for MitoDrift, which is 14 to 20 times less (Fig. 1b).

**Figure 1:**
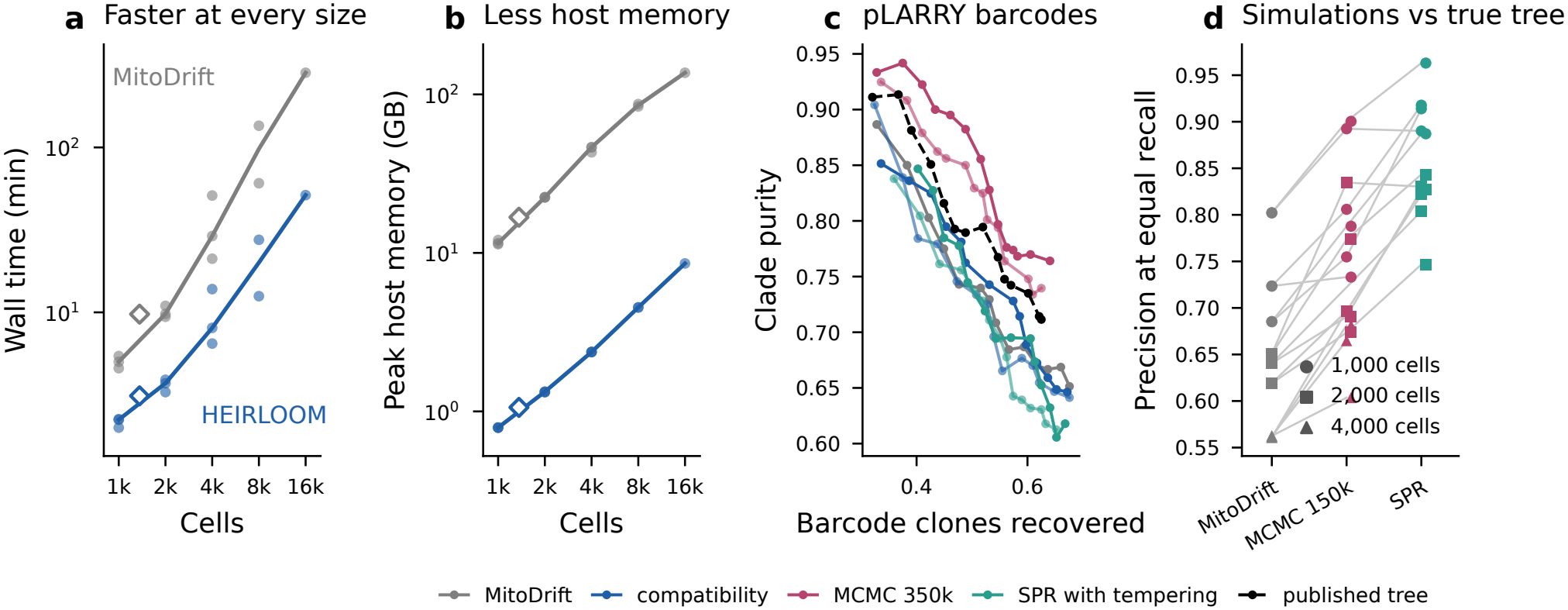
HEIRLOOM returns the tree of MitoDrift faster, and longer analyses give more precise clades. (a) Wall clock time and (b) peak host memory against the number of cells (series A with 400 variants, diamonds pLARRY), same host and settings. (c) pLARRY, fraction of supported clades whose cells share one lentiviral barcode (precision) against the fraction of barcode clones recovered by a pure clade (recall), for support thresholds from 0.3 to 0.95. MCMC 350k, compatibility mode with an MCMC of 350,000 iterations. Light lines, second seed. (d) Series B, precision of supported clades against the true tree at the recall of MitoDrift with support 0.5 or higher, for MitoDrift, an MCMC of 150,000 iterations and the SPR search with parallel tempering. One line per simulation and seed.

### Accuracy

We ran each HEIRLOOM setting with two MCMC seeds. Compatibility mode returned the tree of MitoDrift on all 8 datasets of series B, and its precision differed from that of MitoDrift by 0.01 to 0.05. Two seeds of the same setting differed by up to 0.08.

On pLARRY, an MCMC of 150,000 iterations, which took 8 min against 9.8 min for MitoDrift, raised the purity of clades with support 0.5 or higher from 0.69 to 0.73 and 0.76 at the same recall. With 350,000 iterations (17 min) purity was 0.75 and 0.77, above that of the published tree (0.74), and the best F1 score rose from 0.66 to 0.68 and 0.70 (Fig. 1c). The maximum likelihood tree did not change, so the gain comes from better estimated clade supports. A deeper search did not help on these data. With the standard MCMC the SPR search gave purity 0.64 and 0.69, and more NNI iterations 0.64 and 0.69. The published tree is reproduced in shape when NJ is run on one core, the default of MitoDrift (Sackin index 62,137 against 62,149, compared with 60,786 for ten cores).

On series B, at the recall reached by MitoDrift with clade support 0.5 or higher, the SPR search (run up to 2,000 cells) had a precision of 0.75 to 0.96 against 0.62 to 0.80 for MitoDrift (Fig. 1d). In all 11 runs where the comparison was possible the gain, from 0.09 to 0.23, exceeded the largest difference between seeds, and the best F1 score was higher in all 12 runs. The MCMC of 150,000 iterations raised precision in all 15 comparable runs, by 0.01 to 0.18, and 100 NNI iterations by 0.05 to 0.18, including 4,000 cells. Trees from MitoDrift had a Sackin index 2.0 to 4.2 times that of the true tree. SPR trees were more balanced, at 1.5 to 2.3 times the true value, and closer to it in 11 of 12 runs. The fraction of internal nodes carrying a single cell did not change with any setting.

### Bone marrow progenitors

After keeping variants with alternative reads in at least 10 cells, the Young2 progenitors had 7,677 cells and 1,067 variants. MitoDrift took 1 h 02 min and 115 GB of host memory and HEIRLOOM took 10.5 min and 6.4 GB, and the two trees were identical (0 of 15,348 bipartitions). The MitoDrift run shared the host with a HEIRLOOM job using four CPU threads. Clade supports from these two equivalent runs differed by 0.13 on average, against 0.06 on pLARRY. An MCMC of 150,000 iterations (19 min) reduced the difference between two seeds to 0.07 and the number of clades with support 0.5 or higher from 1,758 for MitoDrift to 689 and 647. The default MCMC therefore overstates support on data of this size. In all four runs, supported clades of up to 50 cells with two or more committed progenitors were more often restricted to one lineage, lymphoid or myeloid, than expected by permuting cell labels (25 to 27% against 21 to 22% at support 0.5, z from 1.8 to 3.6, Supplementary Table S6).

### Prediction of held out variants

Without a true tree, a tree can be judged by how well it predicts variants that were not used to build it. We split the variants carried by two or more cells into five folds (three for Young2), built the tree without one fold and scored that fold under the Wright-Fisher model with the parameters fitted on the remaining variants (Supplementary Section S7). Permuting the cells of the tree lowered the score on every dataset. On the simulations the true tree scored highest in all 9 folds, and the SPR tree scored higher than the tree of MitoDrift in 8 of 9 folds, by 0.7 to 3.5 log likelihood units per held out variant, which recovers up to 21% of the gap to the true tree. On pLARRY the trees of MitoDrift, of 100 NNI iterations and of the SPR search differed by at most 3% of the gap to the permuted tree, with no consistent sign, in line with the clade purity above. On Young2 the permuted tree scored only 0.9% lower, so at this coverage held out variants are too weak to rank trees.

### Dependence on the number of threads

With `ncores_nj` set to 1 or 10, MitoDrift sums distances in a different order. This changed the final tree of MitoDrift in 8 of 20 simulated datasets, by up to 2,986 of 15,994 bipartitions, while the distance to the true tree was the same to three decimals (Supplementary Table S7). The published pLARRY tree matches a run on one core. HEIRLOOM reproduces either setting, so a MitoDrift result can be reproduced only when the thread count is reported.

## 4 Conclusion

HEIRLOOM reproduces the tree of MitoDrift from the same input, step by step, and runs a full analysis several times faster with an order of magnitude less host memory. The time saved can be spent on longer analyses. A longer MCMC gives purer clades on lentiviral barcodes, and a deeper search gives more balanced trees and more precise clades on simulated data, where it also predicts held out variants better. On a large public dataset of bone marrow progenitors it also showed that clade supports from the default MCMC are not reproducible at this scale and that results depend on the thread count. Because the output is a MitoDrift object, existing analyses of lineage and cell state can switch tools without changes.

## Data availability

The pLARRY data are available on figshare [2]. ReDeeM mutation calls are available from GEO (GSE219015) and the annotated cell objects from figshare [4]. Simulation code, simulated data and run scripts are in the software repository.

