## Supplementary_Material for "HEIRLOOM: GPU accelerated reconstruction of single cell lineage trees from mitochondrial heteroplasmy"

### Supplementary information for HEIRLOOM: GPU accelerated reconstruction of single cell lineage trees from mitochondrial heteroplasmy


Ivan Merelli


#### S1 Simulated data

Simulations use the generative model of MitoDrift on a known tree (script `sim/sim_wf.py` in the repository). The tree of $n$ cells grows by binary splitting of a randomly chosen tip, with probability proportional to the exponential of a heritable fitness. Each daughter inherits the fitness of its parent and gains one unit with probability 0.002, which produces a few clonal expansions. Variant allele frequencies take $k + 2 = 22$ discrete states. The root is in the wild type state, and every edge applies the transition matrix of MitoDrift with population size 600, mutation rate $\varepsilon = 10^{-4}$ and $n_{\text{gen}} = 6$ generations of Wright-Fisher drift. Sites are simulated in batches and kept when two or more cells, but not all, carry the variant, until the target number of variants is reached. Read depth is Poisson with mean 30 times a cell factor and a variant factor, both log normal with standard deviation 0.5, and 10% of observations are set to zero depth. Alternative reads are binomial with probability equal to the allele frequency of the state plus an error rate of $1.5 \times 10^{-5}$, capped at one minus the error rate.

Series A has 400 variants, three simulations with 1,000, 2,000 and 4,000 cells, two with 8,000 and one with 16,000 cells. Series B has as many variants as half the number of cells, three simulations with 1,000 and 2,000 cells and two with 4,000 cells.

#### S2 Runs

MitoDrift 1.1.0 was run with `run_mitodrift_em.R` and options `ml_iter 10`, `tree_mcmc_iter 35000`, `tree_mcmc_chains 8`, `tree_mcmc_burnin 3500`, `tree_mcmc_batch_size 2000`, and 10 cores for every step, including `ncores_nj 10`. HEIRLOOM compatibility mode used `nj_dist manhattan`, `min_depth 1`, `ml_method nni-exhaustive`, `ml_iter 10`, `tempering false`, `mcmc_chains 8`, `mcmc_iter 35000`, `mcmc_burnin 3500` and `r_ncores_nj 10`. The other settings change only the options listed in Table S1. Both tools ran on the same host with 10 CPU threads, and HEIRLOOM used one NVIDIA RTX PRO 6000 GPU.

**Table S1:** Settings beyond compatibility mode.

| Setting | Options |
| --- | --- |
| 100 NNI | `ml_iter 100` |
| MCMC 150k | `mcmc_iter 150000`, `mcmc_burnin 15000` |
| MCMC 350k | `mcmc_iter 350000`, `mcmc_burnin 35000` |
| SPR with tempering | `ml_method spr`, `param_fit em`, `tempering true` |
| NJ on one core | `r_ncores_nj 1` |

#### S3 Accuracy measures

Clades are rooted. A clade with support of at least $\tau$ is kept, as in the trimming of MitoDrift. For simulations, precision is the fraction of kept clades with two or more cells that are clades of the true tree, and recall is the fraction of true clades with five or more cells that are kept. For pLARRY, purity is the fraction of kept clades with two or more barcoded cells whose barcoded cells all share one lentiviral barcode, and recall is the fraction of barcode clones with two or more cells that are covered by a pure clade. Each setting gives one curve of precision against recall over $\tau$ from 0.3 to 0.95. Precision at equal recall is read from this curve, by linear interpolation, at the recall of MitoDrift with $\tau = 0.5$. It is not computed (n.c.) when the curve does not reach that recall. The best F1 score is the maximum over $\tau$ of the harmonic mean of precision and recall. The Sackin index is the sum of the depths of all leaves, and a single cell node is an internal node with exactly one leaf child.

### S4 Results

**Table S2:** pLARRY. Purity at the recall of MitoDrift with support 0.5 or higher, best F1 score and Sackin index of the maximum likelihood tree.

| Setting | Purity at equal recall | Best F1 | Sackin index |
|---|---:|---:|---:|
| MitoDrift, standard settings | 0.69 | 0.66 | 60,786 |
| Compatibility mode, seed 1 | 0.70 | 0.66 | 60,786 |
| Compatibility mode, seed 2 | 0.68 | 0.66 | 60,786 |
| Compatibility mode, NJ on one core | 0.70 | 0.67 | 62,137 |
| 100 NNI, seed 1 | 0.69 | 0.66 | 60,808 |
| 100 NNI, seed 2 | 0.64 | 0.65 | 60,808 |
| SPR with tempering, seed 1 | 0.69 | 0.65 | 37,665 |
| SPR with tempering, seed 2 | 0.64 | 0.63 | 22,711 |
| MCMC 150,000 iterations, seed 1 | 0.76 | 0.68 | 60,786 |
| MCMC 150,000 iterations, seed 2 | 0.73 | 0.68 | 60,786 |
| MCMC 350,000 iterations, seed 1 | 0.77 | 0.70 | 60,786 |
| MCMC 350,000 iterations, seed 2 | 0.75 | 0.68 | 60,786 |
| SPR with MCMC 150,000 iterations, seed 1 | 0.75 | 0.67 | 37,665 |
| SPR with MCMC 150,000 iterations, seed 2 | 0.70 | 0.65 | 22,711 |
| Published tree | 0.74 | 0.67 | n.c. |

**Table S3:** Series B. Precision at the recall of MitoDrift with support 0.5 or higher. Numbers 1 and 2 are the two MCMC seeds. The SPR search was not run on 4,000 cells.

| Dataset | MitoDrift | Compat. 1 | Compat. 2 | 100 NNI 1 | 100 NNI 2 | MCMC 150k 1 | MCMC 150k 2 | SPR 1 | SPR 2 |
|---|---:|---:|---:|---:|---:|---:|---:|---:|---:|
| 1,000 cells, sim. 1 | 0.69 | 0.70 | 0.70 | 0.79 | 0.76 | 0.75 | 0.79 | 0.91 | 0.89 |
| 1,000 cells, sim. 2 | 0.80 | 0.79 | 0.81 | 0.85 | 0.87 | 0.89 | 0.90 | 0.89 | 0.96 |
| 1,000 cells, sim. 3 | 0.72 | 0.77 | 0.75 | 0.81 | 0.84 | 0.81 | 0.73 | 0.92 | n.c. |
| 2,000 cells, sim. 1 | 0.65 | 0.64 | 0.67 | n.c. | 0.83 | 0.83 | 0.77 | 0.83 | 0.84 |
| 2,000 cells, sim. 2 | 0.64 | 0.62 | 0.61 | 0.76 | 0.78 | n.c. | 0.69 | 0.80 | 0.83 |
| 2,000 cells, sim. 3 | 0.62 | 0.67 | 0.67 | 0.77 | 0.76 | 0.70 | 0.67 | 0.82 | 0.75 |
| 4,000 cells, sim. 1 | 0.56 | 0.54 | 0.54 | 0.69 | 0.71 | 0.66 | 0.60 | n.c. | n.c. |
| 4,000 cells, sim. 2 | 0.56 | 0.59 | 0.61 | 0.70 | 0.72 | 0.70 | 0.68 | n.c. | n.c. |

**Table S4:** Series B. Best F1 score over support thresholds.

| Dataset | MitoDrift | Compat. 1 | Compat. 2 | 100 NNI 1 | 100 NNI 2 | MCMC 150k 1 | MCMC 150k 2 | SPR 1 | SPR 2 |
|---|---:|---:|---:|---:|---:|---:|---:|---:|---:|
| 1,000 cells, sim. 1 | 0.25 | 0.25 | 0.25 | 0.28 | 0.27 | 0.25 | 0.25 | 0.32 | 0.29 |
| 1,000 cells, sim. 2 | 0.31 | 0.31 | 0.32 | 0.33 | 0.33 | 0.32 | 0.32 | 0.36 | 0.40 |
| 1,000 cells, sim. 3 | 0.23 | 0.23 | 0.23 | 0.27 | 0.27 | 0.24 | 0.23 | 0.28 | 0.30 |
| 2,000 cells, sim. 1 | 0.19 | 0.19 | 0.19 | 0.22 | 0.21 | 0.20 | 0.20 | 0.22 | 0.22 |
| 2,000 cells, sim. 2 | 0.20 | 0.20 | 0.20 | 0.22 | 0.22 | 0.20 | 0.20 | 0.23 | 0.22 |
| 2,000 cells, sim. 3 | 0.17 | 0.17 | 0.17 | 0.19 | 0.19 | 0.17 | 0.17 | 0.19 | 0.19 |
| 4,000 cells, sim. 1 | 0.21 | 0.21 | 0.21 | 0.22 | 0.22 | 0.21 | 0.21 | n.c. | n.c. |
| 4,000 cells, sim. 2 | 0.18 | 0.18 | 0.18 | 0.20 | 0.20 | 0.19 | 0.19 | n.c. | n.c. |

### S5 Bone marrow progenitors

We used donor Young2 of the ReDeeM study (Weng *et al.*, Nature 2024). Mutation calls of the redeemV pipeline (GEO GSE219015) were processed with redeemR, with consensus filtering, removal of variants within 9 bp of read

**Table S5:** Series B. Shape of the maximum likelihood trees and of the true tree.

| | Sackin index | | | | | Fraction of single cell nodes | | | | |
|---|---|---|---|---|---|---|---|---|---|---|
| Dataset | True tree | MitoDrift | 100 NNI | SPR 1 | SPR 2 | True tree | MitoDrift | 100 NNI | SPR 1 | SPR 2 |
| 1,000 cells, sim. 1 | 12,416 | 29,491 | 29,546 | 20,101 | 18,018 | 0.32 | 0.47 | 0.45 | 0.46 | 0.46 |
| 1,000 cells, sim. 2 | 12,618 | 33,008 | 33,066 | 26,315 | 22,695 | 0.33 | 0.43 | 0.43 | 0.41 | 0.44 |
| 1,000 cells, sim. 3 | 15,733 | 39,077 | 38,111 | 31,131 | 35,933 | 0.32 | 0.43 | 0.43 | 0.45 | 0.47 |
| 2,000 cells, sim. 1 | 27,723 | 108,331 | 108,001 | 59,637 | 55,561 | 0.35 | 0.46 | 0.45 | 0.46 | 0.45 |
| 2,000 cells, sim. 2 | 28,761 | 89,966 | 90,439 | 56,454 | 52,618 | 0.36 | 0.44 | 0.43 | 0.43 | 0.44 |
| 2,000 cells, sim. 3 | 34,289 | 69,167 | 65,752 | 72,997 | 68,353 | 0.34 | 0.42 | 0.42 | 0.44 | 0.43 |
| 4,000 cells, sim. 1 | 61,378 | 186,933 | 186,716 | n.c. | n.c. | 0.34 | 0.45 | 0.45 | n.c. | n.c. |
| 4,000 cells, sim. 2 | 65,650 | 273,085 | 272,557 | n.c. | n.c. | 0.33 | 0.46 | 0.46 | n.c. | n.c. |

ends and model based cleaning. Variants with pseudobulk allele frequency above 0.75 were removed as germline, and variants with allele frequency above 0.05 in at least three cells were kept. This gave 17,386 cells and 2,708 variants for the donor. We kept the progenitor (HSPC) library, the variants with alternative reads in at least 10 of its cells and the cells carrying at least one of them, which gave 7,677 cells and 1,067 variants. ATAC barcodes were translated to RNA barcodes with redeemR to attach the cell types of the annotated objects released by the ReDeeM authors (figshare, doi:10.6084/m9.figshare.23290004.v1). Of the 7,677 cells, 6,492 received a cell type. MitoDrift and compatibility mode used the settings of Section S2. The MitoDrift run shared the host with a HEIRLOOM job using four CPU threads.

Lineage restriction was measured on supported clades of 2 to 50 cells containing two or more committed progenitors (STD_Cat Lym_P or Mye_P in the published annotation). A clade is lineage restricted when all its committed progenitors belong to one category. The expected fraction was obtained by permuting cell labels 200 times and z is the difference from the mean in units of the permutation standard deviation.

**Table S6:** Young2 progenitors. Support MAD, mean absolute difference of clade supports. Clades 0.5 and 0.7, clades with support of at least 0.5 and 0.7. Pure, Expected and z refer to lineage restriction of clades with support 0.5 or higher.

| | Time | Memory (GB) | Support MAD | Clades 0.5 | Clades 0.7 | Pure (%) | Expected (%) | z |
|---|---|---|---|---|---|---|---|---|
| MitoDrift, standard settings | 1:01:44 | 115 | 0.13 (with compatibility) | 1,758 | 798 | 25.2 | 21.0 | 3.6 |
| Compatibility mode, seed 1 | 10:30 | 6.4 | 0.13 (with MitoDrift) | 1,866 | 857 | 24.9 | 21.2 | 2.9 |
| MCMC 150,000 iterations, seed 1 | 19:19 | 16.2 | 0.07 (between seeds) | 689 | 304 | 26.5 | 21.8 | 3.0 |
| MCMC 150,000 iterations, seed 2 | 19:21 | 16.2 | 0.07 (between seeds) | 647 | 251 | 25.4 | 22.1 | 1.8 |

### S6 Number of threads

MitoDrift computes the distance matrix for NJ with `stats::dist` when `ncores_nj` is 1 and with `parallelDist::parDist` otherwise. The two sum the same terms in a different order. We ran compatibility mode with `r_ncores_nj 1`, which reproduces MitoDrift on one core, and compared the final tree with that of MitoDrift run with `ncores_nj 10`.

### S7 Held out variants

Variants with alternative reads in two or more cells were assigned at random (seed 1) to five folds for pLARRY and the simulations of series B with 1,000 and 2,000 cells, and to three folds for Young2. For each fold, HEIRLOOM built the maximum likelihood tree from all other variants with the search of MitoDrift (10 NNI iterations, the tree of MitoDrift), with 100 NNI iterations, or with the SPR search and EM parameter fit. Only the first two folds of the 1,000 cell simulations and the first fold of the 2,000 cell simulations and of Young2 were run, and 100 NNI iterations were run on pLARRY, the first 1,000 cell simulation and Young2, because the SPR search took up to 2.5 h per fold on a shared GPU. The held out variants were scored by the log likelihood of their read counts under the Wright-Fisher hidden Markov tree, summed over variants, with the parameters ($\varepsilon$, error rate and $n_{\text{gen}}$ rounded down) fitted by each run on its training variants. Two references were scored with the parameters of the MitoDrift tree: the same tree with the cells permuted at random, and for simulations the true tree restricted to the cells of the run. Clade supports do not enter this score.

**Table S7:** Final trees with NJ distances computed as on 10 cores and as on 1 core. Normalised RF, Robinson Foulds distance to the true tree divided by the number of bipartitions.

| Dataset | RF between final trees | Normalised RF to true tree, 10 cores | Normalised RF to true tree, 1 core |
| --- | ---: | ---: | ---: |
| A, 1,000 cells, sim. 1 | 0 of 1,994 | 0.834 | 0.834 |
| A, 1,000 cells, sim. 2 | 0 of 1,994 | 0.802 | 0.802 |
| A, 1,000 cells, sim. 3 | 0 of 1,994 | 0.806 | 0.806 |
| A, 2,000 cells, sim. 1 | 606 of 3,994 | 0.882 | 0.882 |
| A, 2,000 cells, sim. 2 | 0 of 3,994 | 0.879 | 0.879 |
| A, 2,000 cells, sim. 3 | 22 of 3,994 | 0.891 | 0.891 |
| A, 4,000 cells, sim. 1 | 2,246 of 7,994 | 0.942 | 0.942 |
| A, 4,000 cells, sim. 2 | 152 of 7,994 | 0.942 | 0.942 |
| A, 4,000 cells, sim. 3 | 0 of 7,994 | 0.941 | 0.941 |
| A, 8,000 cells, sim. 1 | 10 of 15,994 | 0.969 | 0.969 |
| A, 8,000 cells, sim. 2 | 2,986 of 15,994 | 0.971 | 0.971 |
| A, 16,000 cells, sim. 1 | 20 of 31,994 | 0.979 | 0.979 |
| B, 1,000 cells, sim. 1 | 78 of 1,994 | 0.790 | 0.790 |
| B, 1,000 cells, sim. 2 | 0 of 1,994 | 0.723 | 0.723 |
| B, 1,000 cells, sim. 3 | 0 of 1,994 | 0.765 | 0.765 |
| B, 2,000 cells, sim. 1 | 0 of 3,994 | 0.791 | 0.791 |
| B, 2,000 cells, sim. 2 | 0 of 3,994 | 0.777 | 0.777 |
| B, 2,000 cells, sim. 3 | 0 of 3,994 | 0.802 | 0.802 |
| B, 4,000 cells, sim. 1 | 0 of 7,994 | 0.781 | 0.781 |
| B, 4,000 cells, sim. 2 | 0 of 7,994 | 0.799 | 0.799 |

**Table S8:** Log likelihood of held out variants (higher is better). Held out, number of held out variants. Empty cells were not run.

| Dataset | Fold | Held out | MitoDrift tree | 100 NNI | SPR | Permuted cells | True tree |
| --- | --- | ---: | ---: | ---: | ---: | ---: | ---: |
| pLARRY | 1 | 140 | −6,361 | −6,366 | −6,372 | −7,849 | |
| pLARRY | 2 | 140 | −6,584 | −6,577 | −6,571 | −8,354 | |
| pLARRY | 3 | 139 | −6,113 | −6,120 | −6,139 | −7,844 | |
| pLARRY | 4 | 139 | −5,563 | −5,557 | −5,609 | −7,195 | |
| pLARRY | 5 | 139 | −5,431 | −5,436 | −5,371 | −7,277 | |
| B, 1,000 cells, sim. 1 | 1 | 95 | −4,231 | −4,173 | −4,164 | −6,232 | −2,810 |
| B, 1,000 cells, sim. 1 | 2 | 94 | −5,251 | −5,204 | −5,017 | −9,891 | −3,876 |
| B, 1,000 cells, sim. 2 | 1 | 94 | −5,729 | | −5,447 | −11,825 | −4,360 |
| B, 1,000 cells, sim. 2 | 2 | 94 | −7,051 | | −6,719 | −14,888 | −5,309 |
| B, 1,000 cells, sim. 3 | 1 | 94 | −6,335 | | −6,103 | −10,082 | −4,990 |
| B, 1,000 cells, sim. 3 | 2 | 94 | −4,687 | | −4,616 | −8,511 | −3,409 |
| B, 2,000 cells, sim. 1 | 1 | 191 | −12,758 | | −12,765 | −25,977 | −10,027 |
| B, 2,000 cells, sim. 2 | 1 | 193 | −13,326 | | −13,076 | −25,585 | −10,176 |
| B, 2,000 cells, sim. 3 | 1 | 192 | −15,526 | | −15,229 | −29,559 | −11,983 |
| Young2 | 1 | 356 | −63,448 | −63,447 | | −64,017 | |
